# Push It: People with Chronic Stroke and Healthy Adults Can Volitionally Increase Propulsion to Maintain Overground Speeds on an Adaptive Split-belt Treadmill

**DOI:** 10.64898/2026.12.09.770210

**Authors:** Rucha Kulkarni, Jill S. Higginson

## Abstract

**Background:** Propulsion is a major contributor to walking speed and is often impaired in stroke survivors. Prior work suggests that propulsion deficits in stroke survivors may arise from a lower central drive to the muscles that contribute to propulsion like the plantarflexors, and not simply the strength capacity of the muscle. Therefore, it may be beneficial to directly train propulsion during stroke rehabilitation to improve paretic propulsion. An adaptive split-belt treadmill (sATM) has been developed that can target unilateral gait mechanics like propulsion to encourage changes in gait mechanics without limiting gait variability.

**Objective:** The purpose of this study was to determine the effect of an increased unilateral propulsion gain on propulsion and belt speed during walking on the adaptive split-belt treadmill. We hypothesized that young able-bodied adults and people with chronic stroke (PwCS) can volitionally modulate propulsion to maintain walking speed.

**Methods:** Participants performed a series of walking trials on the sATM with varying degrees of increased unilateral propulsion demand, which requires increasing propulsion to maintain belt speeds.

**Results:** Participants increased paretic propulsion while maintaining speed with increased propulsion demand. Notably 71% of our PwCS increased paretic propulsion over minimum detectable change in at least one condition compared to baseline.

**Conclusion:** Our results suggest PwCS can volitionally increase paretic propulsion in response to an adaptive split-belt treadmill to maintain speed. Importantly, the study demonstrates that PwCS were able to increase propulsion over minimum detectable changes, implying that the sATM may have benefits for rehabilitation protocols.

## Introduction

Stroke is a leading cause of disability, with around 94 million cases globally.^1^ Over half of all stroke survivors are affected by hemiparesis, which is the presence of weakened muscles on the paretic (affected) side.^2,3^ This leads to slower walking speeds and impaired walking function.^2,4,5^ Slower walking speeds contribute to a sedentary lifestyle, which increases the chances of recurrence of stroke and decreased quality of life.^1,6–9^ Thus, targeting specific gait impairments to improve walking speed could contribute to post-stroke rehabilitation and prevention of recurrent strokes.

Propulsion is a major contributor to walking speed and is often impaired in stroke survivors.^2,4,5,10–12^ Since propulsion is defined as the positive forces applied by the lower limbs to accelerate the body forward in the next gait cycle^13^, a decrease in propulsion contributes to unstable, asymmetric, and slow gait.^4^ Prior work suggests that propulsion deficits in stroke survivors may arise from a lower central drive to the muscles that contribute to propulsion like the plantarflexors, and not simply the strength capacity of the muscle.^14^ Moreover, people with chronic stroke (PwCS) exhibit a paretic propulsion reserve, and are able to increase paretic propulsion and propulsion symmetry in the presence of an impeding force to their center-of-mass.^15^ Thus, it may be beneficial to directly train propulsion during stroke rehabilitation to improve paretic propulsion.^10,16^

Treadmills are often used in clinical settings as they provide a safe and controlled environment for repetitive training.^17–19^ However, a major challenge with typical treadmills is the lack of instantaneous and adaptive changes in gait, which leads to mixed effectiveness and marginal improvements.^18,20^ Adaptive treadmills (ATMs) have been developed that update the speed of both belts based on the users’ anterior ground reaction forces, step length, and position on the treadmill.^21,22^ Studies have shown that healthy individuals walk on an ATM at a self-selected speed closer to overground walking compared to fixed-speed treadmills^21,22^ with natural stride-to-stride variability^23^ suggesting that ATMs may be more similar to overground walking. These treadmills can improve fast walking speeds in PwCS in comparison to fixed-speed treadmills^24^, and they can increase propulsion in healthy, young adults with increased propulsive demand at steady walking speeds.^21^ However, on average, stroke survivors do not increase their comfortable self-selected speed on the ATM as compared to fixed-speed treadmills.^24^ To date, these ATMs restrict both limbs to the same speed and thus do not target unilateral gait mechanics.

Another challenge with treadmill training is that it lacks the ability to target the paretic limb. In contrast, split-belt treadmill paradigms vary belt speeds on dual-belt treadmills, typically with one belt at twice the speed of the other belt.^25^ Prior work has widely explored using split-belt treadmills to understand interlimb spatiotemporal coordination and target unilateral spatiotemporal metrics or limb symmetry.^25–28^ However, performing walking training on split-belt treadmills has shown mixed results for improving walking speed and gait asymmetry while also constraining healthy gait variability due to the fixed speed on each belt.^26,27,29^ To address these limitations, we developed an adaptive split-belt treadmill that can target unilateral gait mechanics like propulsion to encourage changes in gait mechanics without limiting gait variability.^30^

While prior work has explored the response to increased bilateral propulsion demand on adaptive treadmills^21^, the response of neurologically healthy subjects and PwCS to varying levels of increased propulsion demand on an adaptive split-belt treadmill has yet to be determined. The purpose of this study was to determine the effect of an increased unilateral propulsion gain on propulsion and belt speed during walking on the adaptive split-belt treadmill. We hypothesized that young able-bodied adults and PwCS can volitionally modulate propulsion to maintain walking speed. Specifically, we predicted that with increased unilateral propulsion demand on the sATM: 1) peak unilateral AGRF will increase and 2) treadmill speed will not decrease. This study will determine whether changes in paretic propulsion can be induced on the sATM while maintaining speeds.

## Methods

### 1. Participants

Fourteen neurologically healthy, young adults (25.7 ± 1.6 yrs, 1.7 ± 0.1 m, 76.3 ± 11.7 kg, 7 F) and fourteen adults with chronic stroke (66.2 ± 6.3 yrs, 1.7 ± 0.1 m, 79.4 ± 14.0 kg, 9 F) participated in our study. Participants with chronic stroke (PwCS) were recruited through the Stroke Research Registry at the University of Delaware. Participants in the Young Able-bodied (YA) group self-reported that they had no neurological disorders or significant musculoskeletal conditions that affect walking ability. Participants in the Stroke group were included if they were ≤ 80 years of age and ≤ 250 lbs, and able to walk for at least 4 minutes without assistance from another person. PwCS were excluded if they had any other neurological conditions, musculoskeletal conditions that limited walking, cardiovascular issues, severe respiratory problems, or were unable to communicate with investigators. The University of Delaware Institutional Review Board approved the study protocol (IRB#2068278), and all participants provided written informed consent.

### 2. Experimental Set-up

Participants performed a series of 2-minute trials on an adaptive tied-belt treadmill^21^ and an adaptive split-belt treadmill^30^ (Fig 1). The adaptive tied-belt treadmill updates the speed of the treadmill (i.e. both belts) at each step based on the current speed, average propulsion impulse, average step length between limbs, and the position on the treadmill as a safety factor.^21^ The adaptive split-belt treadmill^30^ updates the speed of each belt independently (*v_i_*_+1_) at each step based on the current speed (*v_i_*), intermediate velocity due to the user’s propulsion impulse of the respective limb (*v_PI_*), and the position on the treadmill as a safety factor (*COM_pos_*):

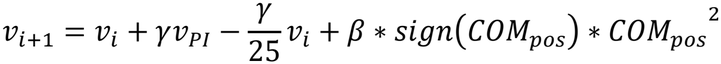

**Fig 1.**
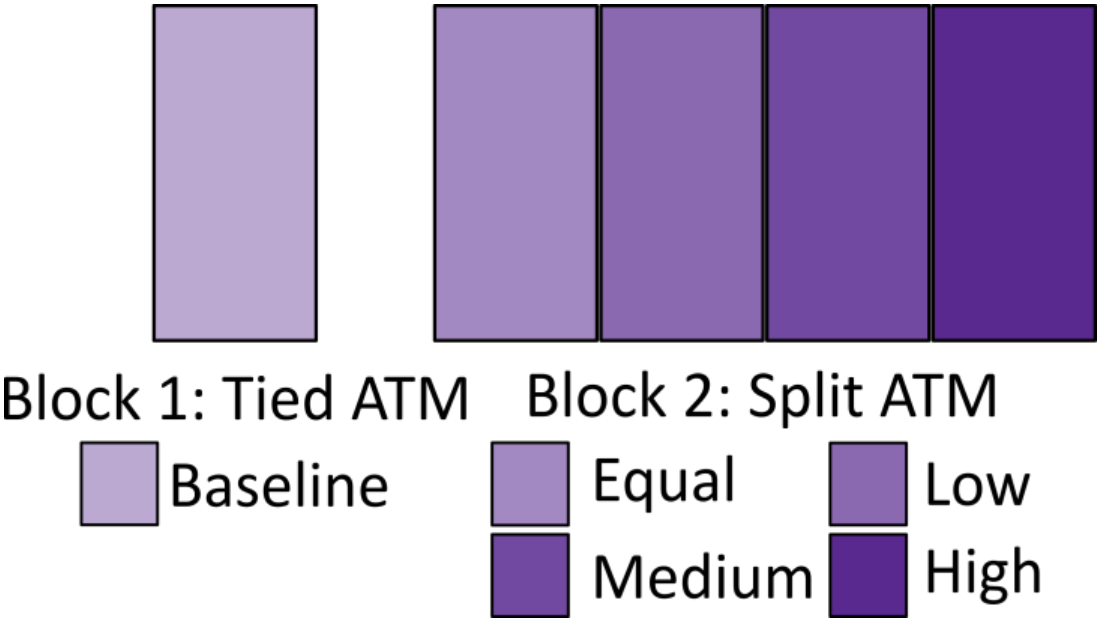
Experimental protocol. Participants performed 5 trials on the tied ATM and sATM.

The position gain (*β*) was a tuned value from prior work^30^:

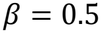

The propulsion gain (*γ*) was calculated using an exponential function where dt is the stance time between belt speed updates^30^:

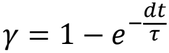

When the propulsion gain (demand) is equal between belts on the sATM, it is equivalent to the adaptive tied-belt treadmill.^21^ Decreasing tau (*τ*) (increasing gamma (*γ*)), or an increased propulsion demand requires higher propulsion at each step to maintain the user’s self-selected walking speed.

Each trial on the adaptive treadmills was always started at 80% of participants’ self-selected overground walking speed for the Stroke group and at 0.8 m/s for the YA group. The maximum speed of the treadmill for the Stroke group was determined as either 150% of the participants’ self-selected overground walking speed or their fastest overground walking speed if the former was uncomfortable. For the YA group, the maximum speed of the treadmill was set to 2 m/s. A physical therapist was present throughout the experiment with the Stroke group.

We collected kinetic (sampling frequency: 2000 Hz) data using Qualisys Track Manager (Qualisys, Stockholm, Sweden) and an instrumented split-belt treadmill (Bertec Corp, Columbus, OH).

### 3. Experimental Protocol

Participants first performed the 10-meter walk test to determine overground walking speeds. Then, they walked on a tied-belt ATM^21^ (2 min, Baseline, Fig 1) to determine their Baseline belt speeds and propulsion. Participants then performed a series of walking trials (2 min each) on the sATM in pseudo-random order. The propulsion gain on the paretic side of the sATM was varied such that 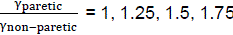 (Equal, Low, Medium, High) in random order, where a higher ratio encourages higher paretic propulsion to maintain walking speed (Fig 1).^21^ YA participants were randomly assigned a “paretic” side (N=7 right). Each trial on the adaptive treadmill lasted 2 minutes, and participants were given up to 5 minutes of acclimatization. Rest breaks were provided between each trial. Participants were instructed to walk at a comfortable speed and to maintain similar speeds between belts. To ensure participants’ safety and comfort on the sATM, the speed difference between belts on the sATM was capped to 0.15 m/s for the Stroke group based on pilot testing. The Stroke group were allowed to use the handrails with a light touch during the experiment.

We also collected the Borg Rating of Perceived Exertion (RPE)^31^ and monitored heart rates during each trial as a proxy of the exertion performed by the Stroke group during each trial. As a safety measure, the trial was stopped and a rest break was taken if the RPE exceeded 15, or if their heart rate exceeded 85% of their maximum allowable age-specific heart rate (220 – age). The physical therapist also monitored blood pressure throughout the experiment.

### 4. Data Processing

Force data were filtered using a low-pass Butterworth filter (cutoff frequency at 30 Hz) via custom MATLAB (Natick, MA) code. Heel-strike and toe-off gait events were identified using a 20 N threshold using vertical ground reaction forces for each gait cycle and were visually inspected and corrected if necessary. Erroneous gait cycles were identified as gait cycles with foot drop or crossover steps and were removed from further analysis.

### 5. Data Analysis

Our primary outcome measures were paretic propulsion and paretic belt speed. Propulsion was measured as the peak anterior ground reaction force (AGRF), as it is strongly correlated to walking speed in PwCS.^32^ Secondary outcomes included non-paretic propulsion and belt speed. To understand unilateral strategies and interlimb coordination, we also quantified anterior (AGRF) and posterior (PGRF) ground reaction impulses, net anterior-posterior impulse, posterior (PGRF) ground reaction force, temporal metrics (Supplemental Materials), as well as differences between limbs (paretic – non-paretic) for all measures. To determine effort and task completion, we also evaluated the Borg Rating of Perceived Exertion (RPE) at the end of each trial for the Stroke group and the difference in belt speeds for both groups.

### 6. Statistical Analysis

The sample size was based on an *a priori* power analysis assuming repeated-measures ANOVA with two groups and within factors of five conditions (effect size = 0.25, alpha-level = 0.05, power = 80%) using G*Power (v3.9.1.7). While the power analysis indicated 11 participants per group, we chose to recruit 14 per group as a conservative estimate.

To determine the effect of propulsion demand on propulsion and belt speeds on the sATM, we evaluated the difference between each condition on the sATM (Equal, Low, Medium, High), and Baseline using non-parametric bootstrapped mean comparisons. We also compared the change in propulsion in each sATM condition relative to Baseline to established minimal detectable changes (MDC, 0.8% Bodyweight) for the Stroke group.^33^ An increase over MDC was used to determine when changes were attributable to the increased propulsion demand.

We also performed repeated measures ANOVA for Borg RPE for the Stroke group between all conditions to evaluate perceived effort. To measure task success represented by measuring belt speed similarity, equivalence testing was performed between belt speeds for both groups using Two One-Sided Test (TOST) procedures with equivalence margins from prior work (margin = 0.248, alpha = 0.05).^30^ We then performed TOST between average belt speeds and overground speeds for both groups using equivalence margins from prior work (Stroke group margin = 0.17, YA group margin = 0.194, alpha = 0.05).^21,30,34^

Holm-Bonferroni corrections were applied for multiple comparisons. The significance level (alpha) was set to 0.05 for all comparisons and all statistical analyses were performed in Python.^35^

## Results

### 1. Peak AGRF

YA participants increased paretic peak AGRF for the Equal (Holm-corrected p <0.001), Low (Holm-corrected p = 0.014), and High (Holm-corrected p = 0.0011) conditions compared to Baseline (Fig 2B). The Stroke group increased paretic peak AGRF for the Equal (Holm-corrected p = 0.038) and Medium (Holm-corrected p = 0.038) conditions compared to Baseline (Fig 3B). Both groups also increased non-paretic peak AGRF for all conditions (Holm-corrected p< 0.001, Fig 2B, Fig 3B).

**Fig 2.**
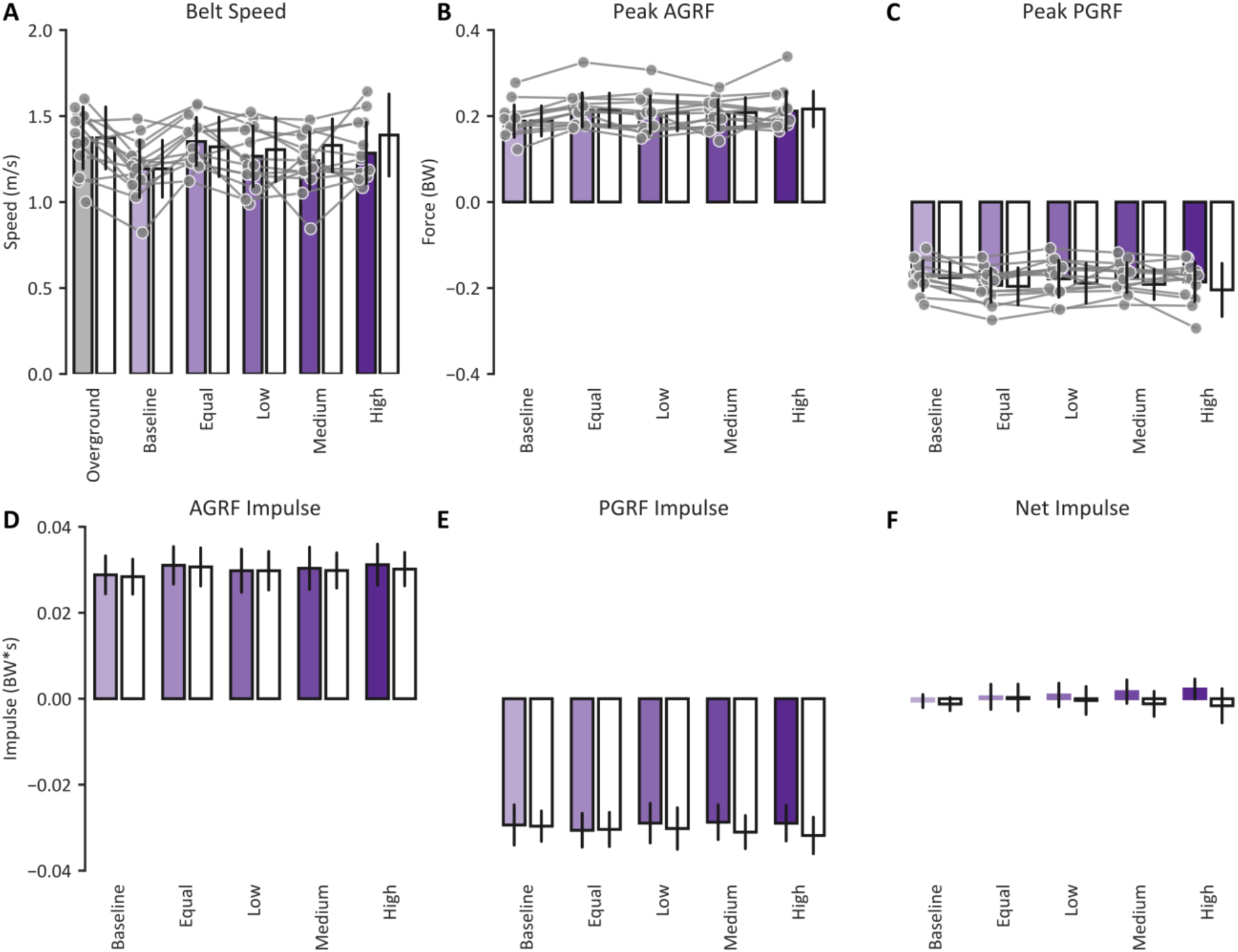
YA Group Results. Shaded (right) bars represent the paretic side. Unshaded bars represent the non-paretic side. Gray lines represent individual participant data.

**Fig 3.**
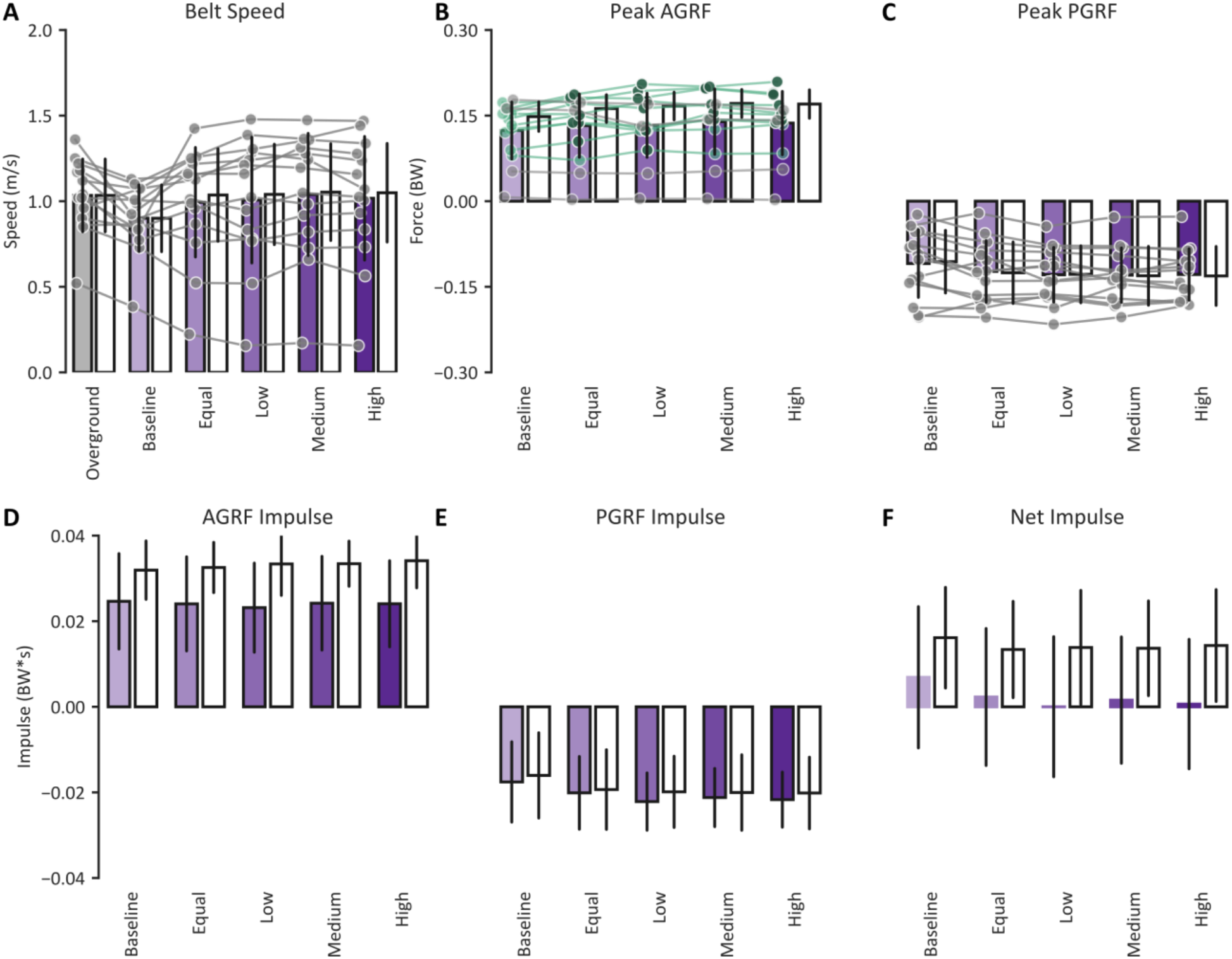
Stroke Group Results. Shaded (right) bars represent the paretic side. Unshaded bars represent the non-paretic side. Gray lines represent individual participant data. Green lines represent participants that increased peak AGRF over MDC (0.08 %BW). Dark green dots represent the conditions in which participants increased peak AGRF over MDC.

To understand the practical significance of any differences in propulsion, we compared the change in peak paretic AGRF in each sATM condition relative to Baseline to previously established minimum detectable changes (MDC, 0.8% Bodyweight).^33^ For 71% (10 of 14) participants in the Stroke group (Fig 3B), they increased peak paretic AGRF over MDC in at least one sATM condition (7 Equal, 7 Low, 8 Medium, 7 High). The maximum increase in peak AGRF over all trials for each of these 10 participants was determined. On average, these 10 participants showed a 23.47 ± 17.55% increase in peak paretic AGRF compared to Baseline.

### 2. Belt speed

The YA group increased “paretic” belt speeds on the sATM in the Equal condition compared to Baseline (Holm-corrected p < 0.001, Fig 2A). Compared to self-selected overground speeds, the YA group walked slower at Baseline (Holm-corrected p<0.001). However, there were no significant differences for either belt for any sATM condition compared to self-selected overground speeds. We found no significant differences compared to Baseline or overground speeds for paretic belt speed for all sATM conditions for the Stroke group (Fig 3A). However, they walked significantly slower in the Baseline condition compared to their overground speeds (Holm-corrected p = 0.0024).

The YA group had slower non-paretic belt speeds (Fig 2A) at Baseline compared to overground walking speeds (Holm-corrected p: Equal = 0.0042, Low = 0.0034, Medium = 0.0034, High < 0.001) and all sATM conditions (Holm-corrected p<0.001). The Stroke group also had slower non-paretic speeds (Fig 3A) in the Baseline trial compared to overground walking speeds (Holm-corrected p = 0.0021). However, they significantly increased non-paretic belt speeds in all sATM conditions compared to Baseline (Holm-corrected p: Equal = 0.019, Low = 0.026, Medium = 0.011, High = 0.0022). Both groups showed no significant differences between the sATM conditions and overground walking speeds.

### 3. Secondary Measures

#### Task success and effort

Both groups successfully completed the task by maintaining equivalent speeds between belts for all trials on the sATM (Holm-corrected p < 0.001). The YA group walked at speeds equivalent to their overground speeds in the Equal (Holm-corrected p = 0.033) and High conditions (Holm-corrected p = 0.047), but not Baseline, Low, or Medium. The Stroke group walked at speeds equivalent to their overground speeds for all conditions except Baseline (Holm-corrected p: Equal = 0.018, Low = 0.020, Medium = 0.018, High = 0.016).

There was no significant effect of condition on Borg RPE for the Stroke group.

#### Kinetic measures

For the YA group, propulsive (AGRF) impulse (Fig 2D) increased in the Equal (Holm-corrected p < 0.014) and High (Holm-corrected p = 0.011) conditions for the “paretic” side and in the Equal (Holm-corrected p = 0.0044) and Medium (Holm-corrected p = 0.019) conditions on the “non-paretic” side. Differences in limbs for peak AGRF were not significantly different for any condition compared to Baseline. Peak braking (PGRF) force increased in the Equal (Holm-corrected p = 0.001) and High (Holm-corrected p = 0.049) conditions on the paretic side, and in all conditions for the non-paretic side (Fig 2C). There were no significant differences between conditions for the difference between limbs for AGRF impulse or peak PGRF. PGRF impulse (Fig 2E) showed no significant differences between conditions on the paretic side. PGRF impulse on the non-paretic side increased (Holm-corrected p = 0.025) and the difference between limbs decreased significantly in the High condition (Holm-corrected p < 0.001). Net impulse (Fig 2F) increased on the paretic side (Holm-corrected p = 0.0029) and the difference between limbs increased (Holm-corrected p < 0.001) in the High condition.

The Stroke group showed no significant differences for the paretic side, non-paretic side, or the difference between limbs for AGRF impulse (Fig 3D). Peak AGRF differences between limbs significantly decreased for all conditions for this group (Holm-corrected p: Equal = 0.028, Low = 0.0099, Medium = 0.039, High = 0.028). Peak PGRF (Fig 3C) increased in the Low (Holm-corrected p = 0.024) and Medium (Holm-corrected p = 0.049) conditions on the paretic side, in all conditions on the non-paretic side (Holm-corrected p: Equal < 0.001, Low = 0.0080, Medium = 0.0021, High = 0.0073), and showed no significant differences between conditions for the difference between limbs. PGRF impulse (Fig 3E) increased in all conditions for the paretic (Holm-corrected p: Equal = 0.0041, Low = 0.0039, Medium = 0.0041, High = 0.0041) and non-paretic sides (Holm-corrected p: Equal < 0.001, Low = 0.011, Medium = 0.0031, High = 0.011), but the difference between limbs did not change significantly between conditions. Net impulse (Fig 3F) significantly decreased for all conditions compared to Baseline on the paretic side (Holm-corrected p: Equal = 0.0044, Low = 0.0044, Medium = 0.0044, High = 0.0055). There were no significant differences on the non-paretic side or between limbs compared to Baseline.

## Discussion

We investigated how increased unilateral propulsion demand affects paretic propulsion in able-bodied adults and people with chronic stroke on an adaptive split-belt treadmill. We hypothesized that YA and PwCS can volitionally modulate propulsion to maintain walking speed in the presence of unilateral resistance. Our results support our hypothesis – participants increased paretic propulsion while maintaining speed with increased propulsion demand compared to Baseline. We have demonstrated for the first time that PwCS can volitionally increase paretic propulsion in response to an adaptive split-belt treadmill to maintain speed.

### Healthy young adults can unilaterally modulate propulsion to maintain overground walking speed on the sATM

We found that participants in the YA group increased their peak AGRF in response to propulsion demand in the Equal, Low, and High conditions compared to Baseline. Overall, these results are consistent with previous work that has demonstrated that healthy, young adults are able to increase propulsion bilaterally.^21,36^ Notably, however, our work demonstrates that we can target propulsion unilaterally to maintain belt speeds.

The YA group showed no significant differences compared to overground walking speeds on the sATM. Interestingly, unlike previous work by Pariser et al. (2022) and Ray et al. (2018), participants walked significantly slower on the tied adaptive treadmill (Baseline) compared to their overground speeds.^21,22^ Participants also walked slower in the Baseline condition compared to the Equal condition. However, we did not instruct participants to walk at specific speeds, but “to walk comfortably and safely”. Therefore, we believe that participants were still walking at speeds they perceived as “comfortable”.

### PwCS can volitionally increase propulsion to maintain overground walking speed on the sATM

Similar to the YA group, participants in the Stroke group increased their peak AGRF in response to propulsion demand. On a group level, participants increased peak AGRF in the Equal and Medium conditions, suggesting that PwCS can increase paretic propulsion volitionally. For PwCS, the increased paretic propulsion demand in the Medium condition likely presented a challenge beyond typical activity, resulting in an increase in peak AGRF to achieve task success. Contrarily, the Hard condition may have been too challenging to maintain increased peak AGRF. Surprisingly, although the Equal condition has symmetrical propulsion demand on both belts, PwCS also exhibited increased paretic propulsion compared to Baseline. Participants may have needed to increase paretic propulsion to maintain similar belt speeds in the Equal condition to offset inherent asymmetry. Since propulsive asymmetry between limbs is a characteristic of hemiparetic gait, it is likely that the belt speeds would be different for these individuals if no changes were made to propulsion, unlike the YA group.

Interestingly, we found that 10 of 14 participants in the Stroke group increased paretic propulsion over minimum detectable changes (MDC) in at least one condition conditions. Although as a group, propulsion significantly increased in the Equal and Medium conditions, there was high variance in all conditions. Previous work has shown heterogeneity in post-stroke impairments, suggesting that different treatments may lead to different outcomes in PwCS. The MDC analysis suggests that selecting a user-specific condition may lead to better outcomes.

For participants that increased propulsion over MDC, the maximum increase in peak AGRF was 23.47 ± 17.55%. Previous research has observed a robust propulsion “reserve” in PwCS that can be accessed when a resistive or impeding force is applied at the center of mass.^15^ Our results suggest that this propulsion reserve was recruited volitionally when challenged by unilateral demand, in contrast to enforcing physical conditions that require more propulsion. As it has been suggested that propulsion deficits may arise from the central drive to the muscles in addition to muscle weakness, the intentional increase in propulsion is an important outcome of our work.^14^ Therefore, we strongly believe that the sATM will allow for better user-specific gait training protocols to improve paretic propulsion, that may transfer to overground walking.

The Stroke group showed no significant differences between paretic speeds on the adaptive treadmills or overground, except between Baseline (tied-adaptive treadmill) and overground walking. This demonstrates that PwCS can maintain walking speeds while increasing propulsion – and as a corollary, they increase propulsion to maintain walking speed. Importantly, this work demonstrates that PwCS tend to walk at speeds close to their overground speeds on the sATM. While previous work on fixed-speed treadmills and adaptive treadmills has shown that stroke survivors walk at slower speeds compared to their overground speeds, our results suggest that participants felt comfortable at their self-selected overground speeds on the sATM.

### Interlimb coordination is modified on the adaptive split-belt treadmill

Our main finding shows that participants increased peak AGRF in response to an increased propulsion demand; however it is important to understand if and how interlimb kinetic and temporal (Supplemental Materials) coordination was altered in response to propulsion demand. While both groups increased non-paretic belt speeds compared to Baseline but not compared to their overground speeds, our results showed that speeds were equivalent between belts for all conditions on the sATM. This demonstrates that participants were able to successfully complete the task.

Participants in the YA group increased peak AGRF and peak PGRF on both sides with no significant changes in the difference between limbs. However, they increased AGRF impulse on both sides and PGRF impulse on the non-paretic side leading to significant changes in the difference between limbs for PGRF impulses. Mechanically, this could be due to two reasons – 1) to maintain dynamic stability and 2) to preserve forward movement. The transition from the single-limb support phase to double-limb support phase requires braking on the contralateral (non-paretic) limb to redirect COM velocity to maintain dynamic stability in response to the increased propulsive forces on the ipsilateral limb (paretic side).^37^ Consequently, to maintain speed on the contralateral limb (by keeping net propulsion and braking forces similar between strides), this limb must now impose enough propulsive forces to continue forward movement.^37^ In addition, previous work has suggested that young, able-bodied adults modulate braking impulse to change speed ^11^. It is possible that these participants modulated their braking impulse on the non-paretic side to help drive increases in net impulse on the paretic side leading to a significant change in the difference between limbs for net impulse.

Contrarily, while the Stroke group increased peak AGRF and PGRF on both sides, there were no significant changes in AGRF impulse on either side and PGRF impulse increased on both sides. Importantly, the difference between limbs (paretic – non-paretic) for peak AGRF decreased such that the increase on the paretic side was greater than the increase on the non-paretic side compared to Baseline. This implies that while on average peak AGRF was slightly larger on the non-paretic side, participants were able to decrease the difference between sides and increase symmetry. Similar to the YA group, it is likely that participants in the Stroke group increased braking to maintain dynamic stability.

### Limitations

It is possible that the imposed restriction of 0.15 m/s difference between belts for the Stroke group may have limited their response to the propulsion demand. While this restriction was imposed for safety reasons, future work should evaluate lowered restrictions or a more gradual familiarization period. Our results showed a decrease in net impulse on the paretic side for the Stroke group, which would theoretically reduce belt speeds. It is important to note that belt speeds are calculated using net impulse as well as position on the treadmill. It is possible that the Stroke group leveraged their position to maintain speed while the increased braking on the paretic side drove a decrease in net impulse. However, they were still able to complete the task and increase peak paretic AGRF, which is an important outcome of this study. Future work should explore changing the position gain on the treadmill to explore changes in responses to increased propulsion demand. It is possible that participants’ use of the handrails may have influenced peak AGRF. However, participants were observed to ensure “light” handrail use and they maintained similar handrail use throughout all conditions. Therefore, handrail use likely did not influence our results.

## Conclusion

The present study showed that young able-bodied adults and people with chronic stroke can modulate propulsion and speed on a novel adaptive split-belt treadmill with an increased propulsion demand. Importantly, the study demonstrates that PwCS were able to increase propulsion over minimum detectable changes, implying that the sATM may have benefits for rehabilitation protocols.

## Acknowledgments

The authors would like to thank the University of Delaware Center for Human Research Coordination, the University of Delaware Stroke Research Registry, and Tamara Wright, PT for their help in participant recruitment and data collection.

## Tables

**Table 1.**
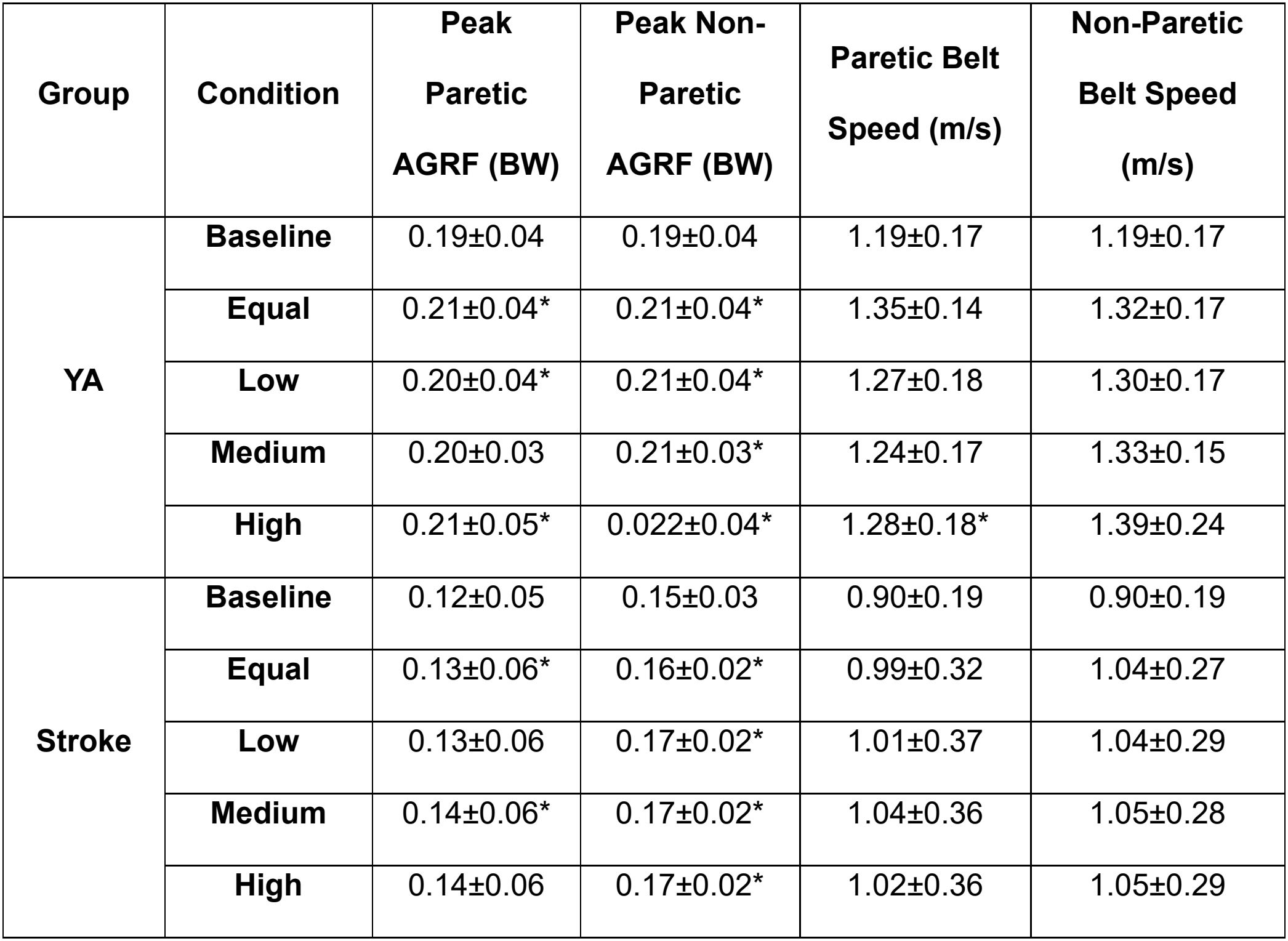
Peak AGRF and belt speeds (mean ± std) for both groups.

| **Group** | **Condition** | **Peak Paretic AGRF (BW)** | **Peak Non-Paretic AGRF (BW)** | **Paretic Belt Speed (m/s)** | **Non-Paretic Belt Speed (m/s)** |
|---|---|---|---|---|---|
| **YA** | **Baseline** | 0.19±0.04 | 0.19±0.04 | 1.19±0.17 | 1.19±0.17 |
|  | **Equal** | 0.21±0.04* | 0.21±0.04* | 1.35±0.14 | 1.32±0.17 |
|  | **Low** | 0.20±0.04* | 0.21±0.04* | 1.27±0.18 | 1.30±0.17 |
|  | **Medium** | 0.20±0.03 | 0.21±0.03* | 1.24±0.17 | 1.33±0.15 |
|  | **High** | 0.21±0.05* | 0.022±0.04* | 1.28±0.18* | 1.39±0.24 |
| **Stroke** | **Baseline** | 0.12±0.05 | 0.15±0.03 | 0.90±0.19 | 0.90±0.19 |
|  | **Equal** | 0.13±0.06* | 0.16±0.02* | 0.99±0.32 | 1.04±0.27 |
|  | **Low** | 0.13±0.06 | 0.17±0.02* | 1.01±0.37 | 1.04±0.29 |
|  | **Medium** | 0.14±0.06* | 0.17±0.02* | 1.04±0.36 | 1.05±0.28 |
|  | **High** | 0.14±0.06 | 0.17±0.02* | 1.02±0.36 | 1.05±0.29 |

