## Supplementary material for "Push It: People with Chronic Stroke and Healthy Adults Can Volitionally Increase Propulsion to Maintain Overground Speeds on an Adaptive Split-belt Treadmill": PWCSandYAVolitionallyIncreasePropulsionSATM_SupplementalMaterials.pdf

### Supplemental Materials

#### Temporal measures

The YA group (Supplemental Fig 1A) decreased overall stance time for the Equal (Holm-corrected $p = 0.0030$), Low (Holm-corrected $p = 0.012$), and High (Holm-corrected $p = 0.017$) conditions on the paretic side, and for all conditions on the non-paretic side (Holm-corrected p: Equal = 0.018, Low = 0.010, Medium = 0.018, High = 0.0032). However, stance time difference between limbs did not change significantly for any condition. While propulsion time was significantly increased for the Equal (Holm-corrected $p = 0.049$), Medium (Holm-corrected $p = 0.019$), and High (Holm-corrected $p < 0.001$) conditions on the paretic side, there were no significant changes for any condition on the non-paretic side, and the difference between limbs was significantly greater only in the High condition compared to Baseline (Holm-corrected $p < 0.001$). Similarly, braking time significantly decreased on the paretic side for the Medium (Holm-corrected $p = 0.020$) and High (Holm-corrected $p < 0.001$) conditions with no significant differences on the non-paretic side for all conditions, and showed a significantly lower limb difference for the High condition (Holm-corrected $p = 0.001$).

Unlike the YA group, the Stroke group (Supplemental Fig 1B) only saw a significant decrease in stance time on the paretic side in the Medium condition (Holm-corrected $p = 0.014$). However, propulsion time decreased significantly (Holm-corrected p: Equal = 0.027, Low = 0.027, Medium = 0.027, High = 0.027) and braking time increased significantly (Holm-corrected p: Equal = 0.028, Low = 0.028, Medium = 0.028, High = 0.028) for all conditions on the paretic side. There were no significant changes for the non-paretic side or limb differences for stance time, propulsion time or braking time.

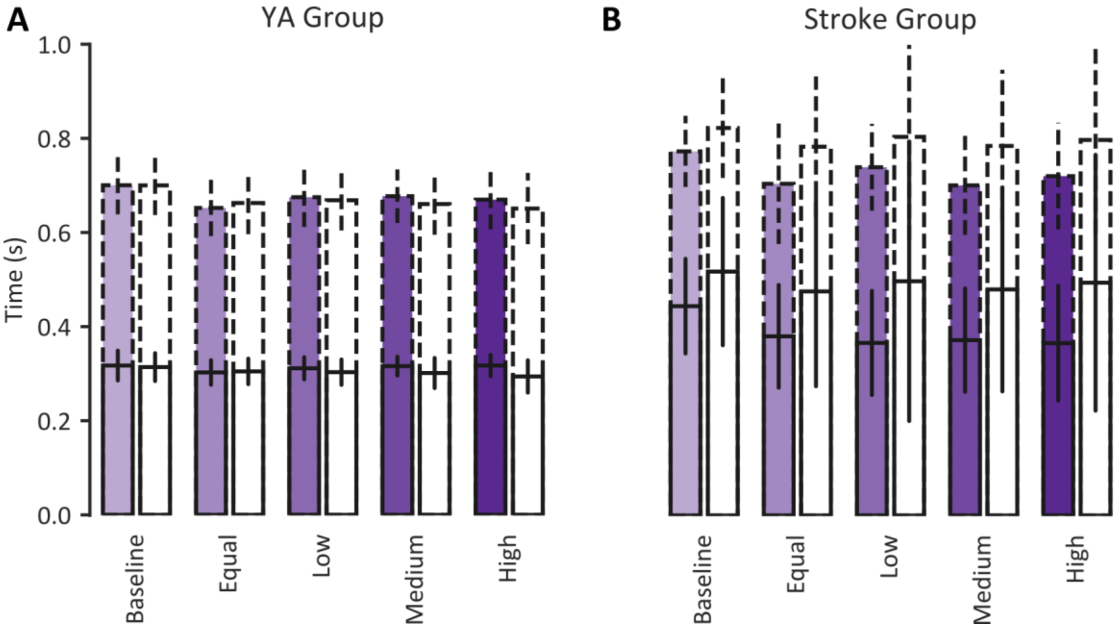


Supplemental Fig. 1 Temporal Measures (A) YA Group (B) Stroke Group. Top dashed bars represent braking time and bottom bars represent propulsion time. The total height of the bars represents stance time. Shaded bars represent the paretic side and unshaded bars represent the non-paretic side.
