## Supplementary material for "Push It: People with Chronic Stroke and Healthy Adults Can Volitionally Increase Propulsion to Maintain Overground Speeds on an Adaptive Split-belt Treadmill": ReadMe_PWCSandYAVolitionallyIncreasePropulsionSATM_Data.pdf

### List of Variables:

Participant No. – Participant Number

Group – Participant Group (Stroke or YA)

Condition – Trial on the adaptive treadmill

Speed Paretic – Speed on the Paretic Side

Speed NonParetic – Speed on the Non-Paretic Side

PkAGRF Paretic – Peak Anterior Ground Reaction Force on the Paretic Side

PkAGRF NonParetic – Peak Anterior Ground Reaction Force on the Non-Paretic Side

AGRF_I Paretic – Anterior Ground Reaction Force Impulse on the Paretic Side

AGRF_I NonParetic – Anterior Ground Reaction Force Impulse on the Non-Paretic Side

PGRF_I Paretic – Posterior Ground Reaction Force Impulse on the Paretic Side

PGRF_I NonParetic – Posterior Ground Reaction Force Impulse on the Non-Paretic Side

PkPGRF Paretic – Peak Posterior Ground Reaction Force on the Paretic Side

PkPGRF NonParetic – Peak Posterior Ground Reaction Force on the Non-Paretic Side

NetI Paretic – Net Impulse on the Paretic Side

NetI NonParetic – Net Impulse on the Non-Paretic Side

StanceT Paretic – Stance Time on the Paretic Side

StanceT NonParetic – Stance Time on the Non-Paretic Side

PTime Paretic – Propulsion Time on the Paretic Side

PTime NonParetic – Propulsion Time on the Non-Paretic Side

BTime Paretic – Braking Time on the Paretic Side

BTime NonParetic – Braking Time on the Non-Paretic Side

RPE – Borg Rate of Perceived Exertion for the Stroke group

**Data:**

1. Participant Data

The participant data tab contains participant ID numbers and a summary of anthropometric measures like sex, age (in years), height (in m), and weight (in kg). It also contains the paretic (Stroke group) or assigned “paretic” (YA group) side. The overground self-selected and fast walking speeds (m/s), as well as maximum speed (m/s) set on the treadmill are also recorded here.

2. Kinetic Speed Data

The KineticSpeed data tab contains the average value for each participant in both groups (Stroke and YA) for belt speeds (m/s), peak AGRF (BW), AGRF impulse (BW*s), PGRF impulse (BW*s), peak PGRF (BW), and net impulse (BW*s) for both limbs (paretic and non-paretic) for all conditions (Baseline, Equal, Low, Medium, and High).

3. RPE Data

The RPE data tab contains Borg RPE data for the Stroke group for all conditions (Baseline, Equal, Low, Medium, and High).

4. Supplemental Temporal Data

The SupplementalTemporal data tab contains data for the supplemental materials. This includes the average value for each participant in both groups (Stroke and YA) for stance time (s), propulsion time (s), and braking time (s) for both limbs (paretic and non-paretic) for all conditions (Baseline, Equal, Low, Medium, and High).
